# AlphaKraken: a robust and scalable pipeline for fully automated proteomics raw data analysis

**DOI:** 10.64898/2026.12.21.775702

**Authors:** Magnus Schwörer, Patricia Skowronek, Michael Baggio Lorenz, Tim Heymann, Igor Paron, Max T. Strauss, Johannes B. Müller-Reif, Matthias Mann

## Abstract

Mass spectrometry (MS)-based proteomics now routinely measures hundreds of samples per day on a single instrument, so raw data can no longer be handled, checked, and analyzed by hand. Here we describe AlphaKraken, a pipeline that fully automates every step from monitoring the acquisition to the analysis of each raw file. It registers each raw file, copies it to a backup system with checksum verification, frees the MS instrument disk, runs any analysis software that has a command-line interface, and stores quality metrics in a database within minutes. Users and AI agents reach the results through a web application, a REST API and an MCP server, and alerts notify users of degrading performance and technical problems. In more than two years of production in our laboratory, AlphaKraken has handled more than 370,000 raw files (600 TB) from up to 13 instruments of three vendors. We report the hardware and effort required at three laboratory sizes, so that readers can judge whether the pipeline fits their own. AlphaKraken is open-source and available under the Apache 2.0 license at https://github.com/MannLabs/alphakraken.

## Introduction

Mass spectrometry (MS)-based proteomics has developed from a qualitative single-sample measure of presence of proteins to a highly accurate quantitative technology, able to quantify thousands of proteins from any sample type within minutes.^1,2^ Sample throughput has risen sharply, and short gradients for 500 samples per day (SPD) are now in routine use.^3^ A further four-fold increase to 2000 SPD can be anticipated within a few years, from even shorter gradients^3,4^ and other advances of liquid chromatography (LC) systems.^5^

Every acquired raw file needs to be moved from the MS instrument to a file backup system, to avoid data loss and local instrument disks running full. As pointed out earlier,^6^ manual data handling is ruled out at this scale, because it takes too much effort and is prone to errors and inconsistencies. The data volume requires disciplined file organization, for example avoiding duplicate copies, and flexibility in the choice of affordable storage.

Problems with sample preparation or the instrument setup should be detected as early as possible, to avoid wasting measurement time and precious samples. The quality of acquired data should therefore be known soon after acquisition, which at this scale also requires automation. Ideally this is done for all samples,^7^ not only for those dedicated to quality control (QC). Recent protocols, e.g. for plasma,^8^ for single-cell,^9^ or for targeted^10^ proteomics experiments, often require third-party software packages with specific parameters and additional input files to extract the relevant QC metrics. Computational resources need to be used efficiently, by scheduling of analysis jobs, by supporting heterogeneous computational resources, and by reusing on-the-fly results in the later combined analysis of multiple raw files, which many software packages support.^11–13^

A pipeline for automated file handling and analysis must ensure low-latency processing of incoming files and must be highly available. At 500 SPD, one hour of downtime delays the on-the-fly feedback for about 20 samples per instrument. Because manual inspection of quality indicators is impractical at scale, users need to be notified proactively about performance or technical issues. Finally, the data must be accessible to other software through APIs and through interfaces for AI agents, so that the pipeline can become part of a wider laboratory automation.

Many partially or fully automated proteomics data pipelines have been described (see Table S1 in the Supporting Information). Most of these tools discover raw files directly at the instrument^6,7,14–25^ and transfer them to a backup file system,^14–17,19,21,23,24,26^ some offer a cloud upload option.^6,14,15,21,24,26^ They automatically analyze every file^6,7,16,17,19,22–26^ or only a (often QC-related) subset,^15,18,20,21,27^ with either a limited^6,7,14,15,17–22,24–27^ or fully customizable^16,23^ set of software packages. Most of them offer a GUI for visualizing the data.^6,7,14,15,17–28^ Many are open-source,^7,15,17,19–23,28^ and support multiple instrument vendors.^7,15,20,21,23,26^ Some are described as designed for scalability.^6,7,16,21–23,26^ Only three can send alerts.^19,22,24^ Purging files from instruments is described for one tool only.^19^ None describes an interface for AI agents, which have become practical only recently.

In our view, a pipeline for high-throughput proteomics should offer all of these functions, implement them in a robust and scalable way, be customizable and able to run continuously without manual intervention. Three recent systems aim at this goal. The MSAID platform^6^ is scalable by design, but is a closed-source commercial online service, with limited support for third-party software. QSample^7^ rapidly extracts QC-related readouts from every raw file, but supports few software packages and only limited upstream file handling. MSConnect^23^ extends its pipeline to combined downstream analysis and is flexible in the employed analysis software, but its design is based on a single orchestration server, which can limit scalability and robustness. None of these three publications mention purging files from instruments, which is a prerequisite for long-term operation, nor an alerting mechanism, which enables users to quickly react to QC-related issues.

Here we present AlphaKraken, a pipeline that covers all of this functionality, and has run in production in our laboratory since August 2024. We first describe its design and the implementation. We then report what it has processed, how quickly results arrive, what the reuse of on-the-fly results saves, and what hardware and effort it takes to run at three laboratory sizes, so that other potential adopters can judge whether it fits their needs. It is available as open-source software at https://github.com/MannLabs/alphakraken under the Apache 2.0 license, highly customizable, supports instruments from Thermo Fisher, Bruker and SCIEX, and any analysis software offering a command-line interface (CLI).

## Methods

### Architecture and deployment

Figure 1 shows a high-level overview of the main technical pipeline components and how they interface with the rest of the general setup (one acquisition PC, compute nodes, local and shared central file system). AlphaKraken is written in Python 3.13 and runs entirely in Docker containers, so that it can be deployed on local PCs, virtual machines or cloud instances regardless of the operating system. Each pipeline component can be run on its own infrastructure (“pipeline nodes”) or be arbitrarily combined with others. We chose Apache Airflow 3.3 as the orchestrating framework for its maturity, its built-in scheduling, logging, and error handling capabilities and because it can run multiple redundant instances of all components. It also provides interfaces (graphical and API) to quickly inspect the status and log information and to alter the system state. The pipeline is modeled as directed acyclic graphs (DAGs) of tasks. A central MongoDB database holds all the business data like raw file information, metrics, and settings. This database and the Airflow-internal database are the only stateful pipeline components.

**Figure 1.**
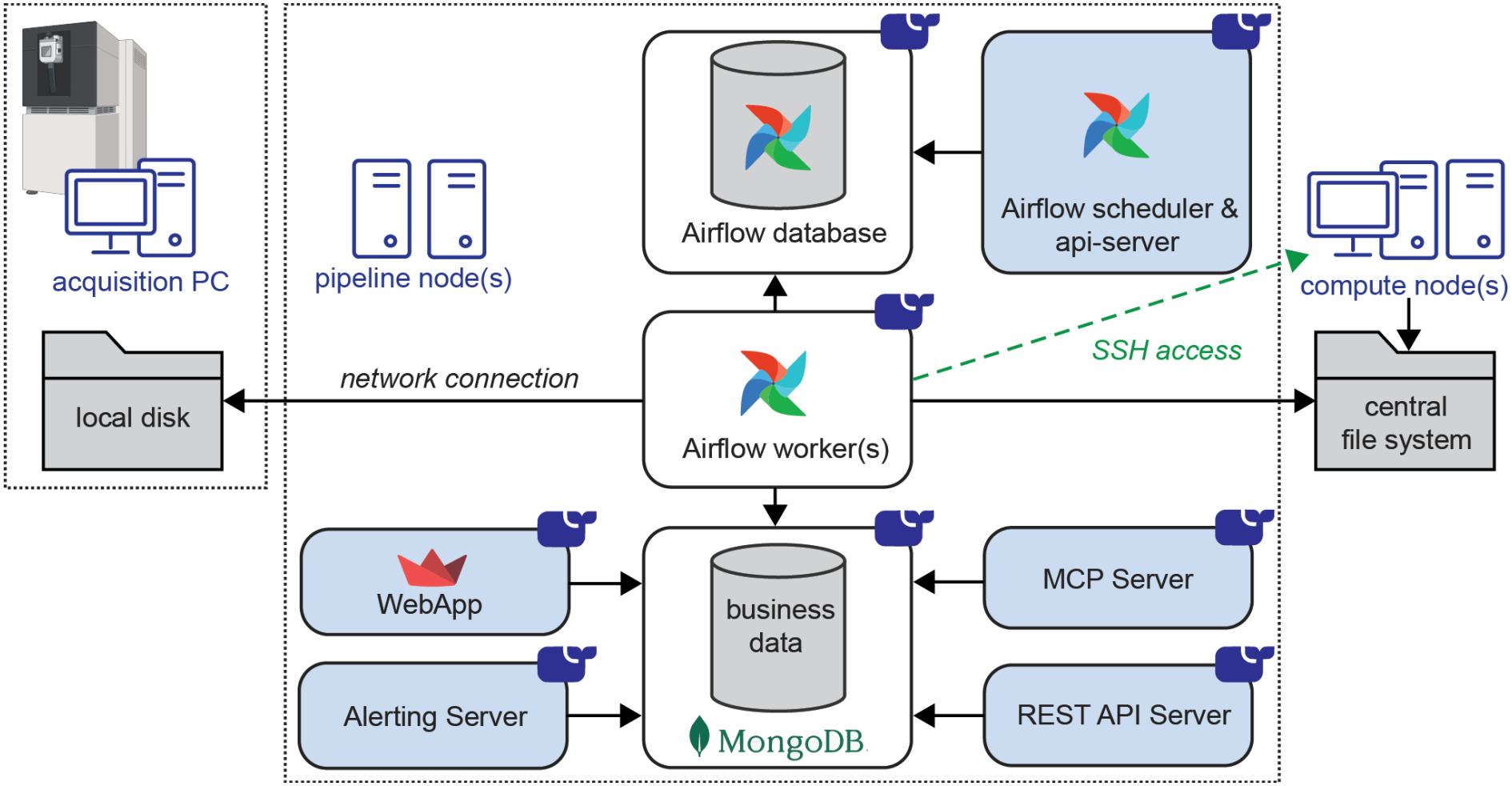
Main technical components: one acquisition PC attached to a mass spectrometer, pipeline nodes, compute nodes, and two file systems. Each of the pipeline components (solid boxes) is a Docker container. Solid lines indicate network connections, the green dashed line an SSH connection. Stateful components are colored gray, user-facing components blue. To keep the visualization simple, the orchestration components of Airflow (PostgreSQL database/Redis and scheduler/api-server) are combined, although they are in fact also separate containers.

An instrument is attached by exposing the acquisition directory of its acquisition PC over the network and mounting it on the pipeline node(s) running the Airflow worker containers. No software is installed on the acquisition PCs, which are often provided and controlled by the vendor. Raw file analysis can run on dedicated “compute nodes” that need to accept incoming SSH connections and to have the analysis software package(s) installed. We recommend a workload manager like Slurm^29^ or a simple queueing system^30^ on these nodes. The pipeline assumes fast network connections of at least 1 Gbit/s and a backed-up central file system shared between pipeline and compute nodes. Alternatively, raw files can be backed up to cloud storage. A technically capable person should be accountable for the setup, deployment and operations of the whole system; we call this person the “operator” in contrast to the normal “user”.

### Raw file handling

Table 1 lists all input, operations and output of the pipeline and Figure 2 gives an overview of the logical components. Raw files are handled by multiple DAGs. An InstrumentWatcher DAG polls the contents of the acquisition directories, registers each detected raw file with a unique ID to the database and starts a downstream AcquisitionHandler DAG. This unique ID is the name of the .raw file, .wiff file, or .d folder, which here will all be referred to as “raw file”. The raw file is assigned to a previously defined “project” (see below) by string-matching of project IDs, or to a fallback project in case of no match. The AcquisitionHandler waits for the end of the acquisition, which it recognizes when the next raw file appears. Files at the end of a queue are detected by their properties not changing anymore. It then computes MD5 checksums for the file(s) associated with the acquisition and stores them in the database to ensure data integrity. Afterwards, it copies the files to the central file system, verifies the copy and triggers the AcquisitionProcessor DAG.

**Figure 2.**
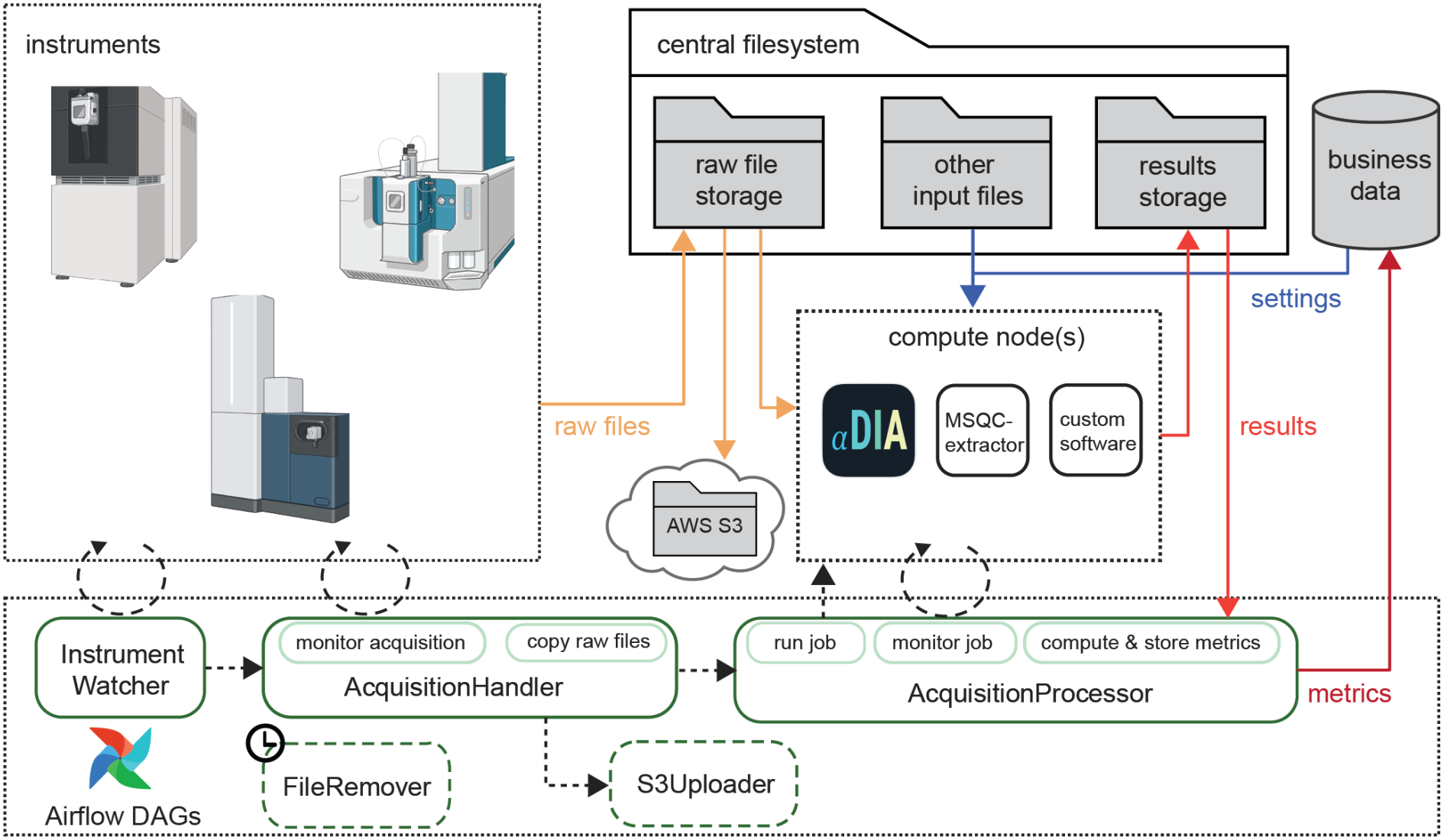
Logical components of the pipeline: main DAGs (green, optional dashed), selected tasks (light green) and data flow (solid lines). After file discovery by the InstrumentWatcher, acquisition is monitored by the AcquisitionHandler which also transfers raw data (orange) to the raw file storage and optionally triggers the S3Uploader to perform cloud upload. The periodically running FileRemover optionally frees instrument disks. The AcquisitionProcessor runs custom software according to project-specific settings (blue), indexes the analysis results (red) and calculates and stores metrics (dark red). See also Table S2 in the Supporting Information for a detailed description of components.

**Table 1.** Input, operations and output of AlphaKraken, grouped by function. The individual components are listed in Table S2.

| **Function** | **Input** | **Operations** | **Output** |
|---|---|---|---|
| Raw file handling | Raw files on acquisition directories of the instruments; project IDs; free-space threshold | Detect and register raw files; compute checksums; copy and verify; optionally upload to cloud storage and purge files from the instrument | Verified raw file copy on the central file system or in the cloud; file status in the database; free instrument disk space |
| Analysis and metrics | Raw file on central file system; project-specific settings (software, parameters, compute resources); input files such as spectral libraries | Submit and monitor jobs of any command-line analysis software on the compute nodes; compute and store metrics | Result tables and checkpoint files on the file system; quality metrics in the database |
| Data access | Database contents; requests from users, custom clients and AI agents | Serve data and manage projects and settings through a web application, a REST API and an MCP server | Interactive views, tables, JSON; file locations for downstream analysis |
| Alerting | Database contents; configurable thresholds | Periodically evaluate instrument performance and system health | Notifications to users and operators through messengers and other channels |

The optional FileRemover DAG purges files from an instrument when its free space falls below a configurable threshold, after checking that an authoritative copy with a matching checksum exists. The optional S3Uploader DAG asynchronously transfers files to any cloud storage with an AWS S3 interface.

### Raw file analysis and metrics

The AcquisitionProcessor DAG collects all settings associated with the raw file’s project, which determine which analysis software package(s) to run, their input parameters, the compute resources and the metrics to compute. It then starts and monitors the analysis job(s), computes the metrics from their results and stores them in the database (cf. Figure 3).

**Figure 3.**
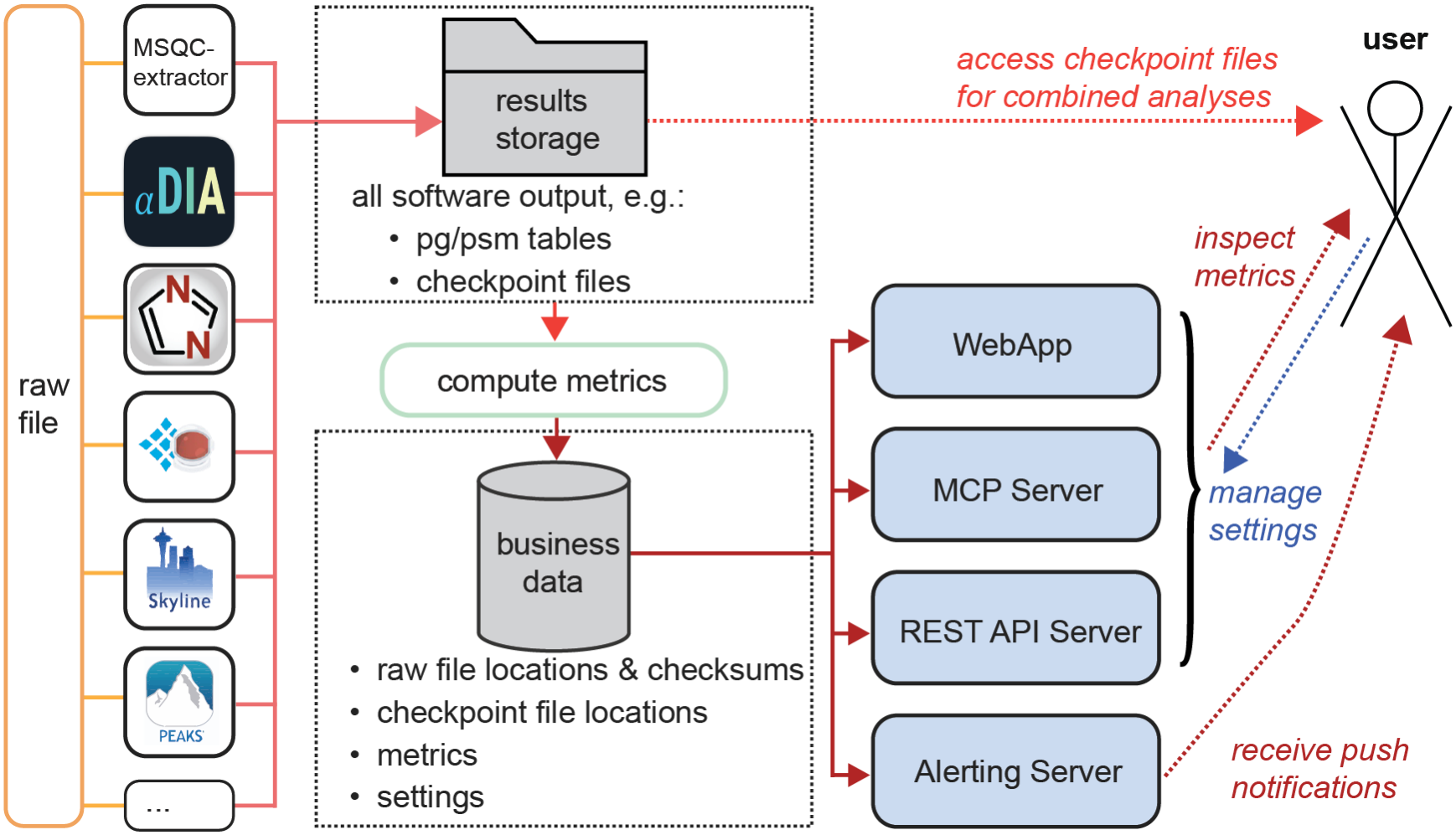
Schematic view of how a raw file (orange) gets processed by one or more analysis software packages, whose results (red), e.g. protein group/peptide-spectrum-match (pg/psm) tables and checkpoint files, are saved to the file system for subsequent metrics computation (dark red) and access by downstream combined analysis. The blue boxes on the right show the several interfaces that allow users/operators to access the data.

The only requirement on the analysis software is that it offers a CLI. AlphaKraken natively supports AlphaDIA^11^ and the MSQC-extractor, which is shipped with the pipeline and computes basic metrics directly from the raw files using AlphaRaw.^31^ We are routinely using DIA-NN,^12^ Spectronaut,^13^ PEAKS Studio^32^ and Skyline^33^ (the latter two wrapped by Apptainer^34^). Jobs are submitted over SSH to a Slurm cluster or directly to Linux, Windows or macOS compute nodes, as defined by the settings. The MSQC-extractor can also run in a Docker container on a pipeline node, which enables deployments on a single machine.

### Data access and alerting

Users can inspect the status and metrics of their raw files in a Streamlit web application, where they also create projects and manage settings (Figure 3). A REST^35^ API and an MCP^36^ server offer the same operations for custom workflows and AI agents, respectively. The REST API serves, for example, analyses in Jupyter notebooks, custom dashboards and laboratory automation systems. The MCP server lets an AI agent judge acquisition quality,^37^ send notifications on criteria that a user states in plain language, or start downstream analyses from the locations of raw files and checkpoint files. An alerting server notifies users and operators on certain events or errors through a wide range^38^ of messengers and other channels. We distinguish two kinds of errors. *Business errors*, such as a search engine failing on a blank sample, are shown to the user with a dedicated status. *Technical errors*, such as an interrupted file copy, are additionally marked as failed in the Airflow interface and are the responsibility of an operator.

### Software engineering

The code is strictly linted, type checked, and unit tested (>80% pytest line coverage). Deployment and maintenance are documented and an AI agent skill is provided that walks operators through the initial setup. Three deployment environments (local, sandbox, and production) allow code changes to be tested without interrupting the production system. Humans designed and wrote the architecture and the core processing logic. Since mid-2025, AI coding agents (Anthropic’s Claude Code) have contributed code, e.g. for refactorings, generalizations and features of the web application. Such code is created according to current best practices,^39,40^ with human review and validation, automated tests, and, for larger changes, in specification-plan-implementation loops, whose intermediate documents are available in the repository history.

### Datasets and benchmarks

Throughput data has been gathered since August 2024 by various versions of the pipeline. Timing data has been collected between January and September 2026. To quantify the effects of reusing results from on-the-fly analysis, we selected 1000 (500 using an 80 SPD gradient, 500 using 120 SPD) recent 5 ng HeLa QC runs from several Thermo Fisher Orbitrap Astral instruments and combined the analysis results to build a match-between-runs (MBR) library with AlphaDIA v2.2.0. All computations were done using a predicted spectral library with AlphaDIA default parameters. For simulating a 2000 SPD gradient, we mimicked a Thermo Fisher instrument by cycling through a set of twelve 200 ng HeLa QC files measured at 500 SPD, creating a copy in the acquisition directory with a new name every 43 seconds. Each appearance of a new file marked the end of the previous acquisition, and time until metrics arrival was measured from this time point. The last file was excluded from the analysis as the pipeline acquisition detection heuristics add a delay of one hour for the last file in a queue. The experiment ran for over 2 days on our production system, i.e. sharing resources with the “real” measurements. All HeLa samples were prepared in-house with a protocol adapted from Heymann et al.^41^

## Results and Discussion

Development started in May 2024, building on experience with the internal predecessor tool *machinekraken*. The first version of AlphaKraken went into production in our laboratory in August 2024, with file handling and project-specific analysis by AlphaDIA on a Slurm cluster. After the first public release of the GitHub repository in April 2025, several laboratories have adopted the pipeline, and their feedback improved generalizability by supporting more use cases and technical setups.

From August 2024 through November 2026, AlphaKraken handled more than 370,000 raw files in our laboratory, amounting to more than 600 TB of data, from up to 13 instruments (cf. Figure 4A-C), serving the results to up to 50 users. Monthly throughput was about 10,000 files during the first year and exceeded 20,000 files in several months of 2026 (Figure 4B). During that period, instrument disks never ran full, and only one raw file was lost. This file got corrupted on our file backup system after the file copy operation was verified, and then purged a few days later. This incident led to a hardening of the file purging, which now explicitly recalculates the checksum of the authoritative copy. It shows both the importance of checksum verification and iterative improvement.

**Figure 4.**
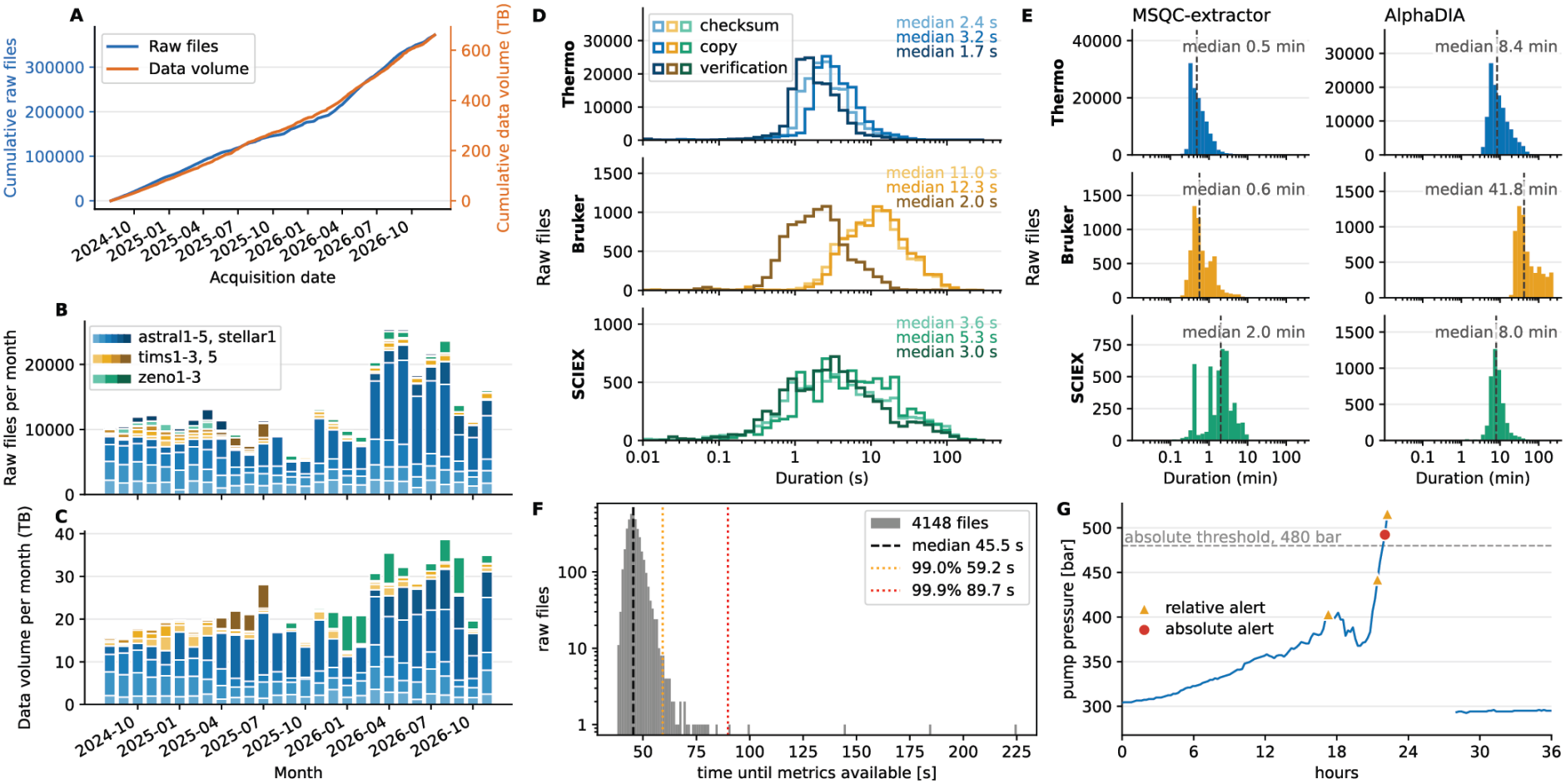
(A) Cumulative number of raw files (blue) and data volume (orange). (B) Number of raw files and (C) data volume per month, colored by instrument. (D) Durations of checksum creation, file copying and verification by vendor. Our Bruker instruments have a 1 Gbit/s network connection, all others 10 Gbit/s. (E) Compute times of MSQC-extractor (left, two AMD EPYC 9374F cores) and AlphaDIA (right, four cores) by vendor. (F) Time from the end of acquisition to availability of the MSQC metrics for 4148 files in a simulated 2000 SPD run. (G) Pump pressure reported by MSQC-extractor over 36 hours. Alerts were sent for a local increase (triangles) and for exceeding the absolute threshold (dot) before the LC column was changed.

Multiple interruptions occurred since pipeline activation, mostly caused by hardware or power failures, and each led to changes to harden the pipeline against future incidents. Deployments and horizontal scaling, partial or full restarts of acquisition PCs, pipeline and compute nodes, only briefly interrupt the system. After a downtime, the pipeline catches up with the latest acquisitions without manual action. This robustness is enabled by the stateless design of most components and the design of the Airflow tasks, which are safe to restart any time. In addition, the flexible deployment options increase stability and availability by enabling distribution of the pipeline (e.g. to use dedicated resources for the stateful database components and for the compute nodes), and redundancy (i.e. running multiple instances of the pipeline components). File handling is also decoupled from analysis, so that a failure of the compute nodes does not affect indexing and backup.

Day-to-day operation needs little attention from operators. Most errors during raw file analysis, such as timeouts and search engine failures, are business errors, i.e. it is the users’ responsibility to inspect and resolve them. Technical errors that remain occur mostly in checksum calculation and file copying, for example after a restart of a respective component, a network error, or a temporary acquisition PC downtime. In such a case the processing of the respective raw file stops, and a message is sent to the operator channel. The operator can then resolve the issue in a defined and documented manner through the Airflow interface, for instance by authorizing a checksum or file overwrite. Because the acquisition PCs and compute nodes are not running any pipeline code, almost all problems can be fixed on the pipeline nodes alone.

### Quality metrics within minutes after acquisition

The value of on-the-fly analysis depends on how soon its results are available, which means all pipeline steps must work at speed. Checksum creation, copying and verification each take a median of a few seconds for Thermo Fisher and SCIEX files, and about 12 seconds or less for files from our Bruker instruments, which have a slower network connection (Figure 4D).

The MSQC-extractor then provides scan counts and median total ion currents for MS1 and MS2 and, for Evosep LC^42^ systems connected to a Thermo Fisher instrument, also median injection times, and the main pump pressure (Table S3). It takes a median of about 30 seconds for files from our Orbitrap Astral instruments (Figure 4E). AlphaDIA adds metrics such as identified precursors and protein groups and chromatographic peak widths (Table S4), with a median run time of less than 9 minutes for Thermo Fisher and SCIEX files. Bruker files take longer, a median of about 42 minutes, because at the time of writing the recent rewrite of the AlphaDIA search algorithm in Rust is not yet available for them.

Because default settings apply to every file, these metrics exist for all samples and not only for dedicated QC runs. Users who define a project can override the default and freely choose software, input parameters, and which metrics to compute, for example intensities of target peptides with Skyline^33^ in a targeted project (see Table S5 for an example project configuration).

To test whether the pipeline can keep up with the throughput expected in the coming years, we simulated an instrument running at 2000 SPD by creating a new raw file every 43 seconds for more than two days on our production system. For the 4148 files, the MSQC metrics were available a median of 45.5 seconds after the end of the acquisition, and within 59.2 seconds for 99% of the files (Figure 4F). The few outliers were caused by waiting in the Slurm queue, competition for network bandwidth, and a brief interruption of the connection to the instrument, all of which the pipeline handled without manual intervention. Metrics therefore arrive at the pace at which files are acquired, even at four times the throughput of today.

Manually monitoring metrics for every run at this throughput is impractical, so the alerting system proactively reports issues that need user attention. As an example, an alert can be set to fire if the pump pressure of an Evosep LC rises by more than 20 bar between runs five acquisitions apart, or above 480 bar in absolute terms. In the case shown in Figure 4G, the pressure rose steadily over a day and triggered a first alert for the local increase. More alerts followed as the pressure spiked, the queue was stopped and the column was changed, after which the pressure returned to its normal range 10.5 hours after the initial alert. Other alerts tell users that their queue has paused for more than three times the last gradient length, and tell operators about lost instrument connections, low disk space and technical errors, often before users notice a problem (Table S6).

### On-the-fly analysis as the first pass of the combined analysis

The computational resources spent on on-the-fly analysis can be considerable, but most of them can be recovered for combined analysis. Search engines like AlphaDIA, DIA-NN or Spectronaut write intermediate checkpoint files for each raw file analyzed. These can be the starting points for subsequent combined analysis, given that the on-the-fly analysis used input parameters suited to the experiment, such as a spectral library for the right species. AlphaKraken indexes the output of every single-file analysis, and the raw files and checkpoint files for a combined analysis can be accessed through the various interfaces.

We measured the benefit on 1000 HeLa QC files. Their on-the-fly analysis with AlphaDIA had taken 82.4 hours in total (all measured on 4 cores), of which 77.2 hours went into the search itself and the remainder was setup and teardown. We estimate that building an MBR library from the raw files would have taken about 78 hours. Starting from the checkpoint files instead, it only took about 35 minutes, a saving of 99%. For a laboratory this means that nearly all the compute for quality control can also serve the subsequent combined analysis.

### Requirements to run AlphaKraken

The flexible deployment options allow the pipeline to be tailored to differently sized laboratories and workloads. Table 2 shows three stable running deployments for our laboratory, the MS core facility of the Max Planck Institute of Biochemistry, and ions.bio GmbH, a small enterprise. The deployment in our laboratory handles about 13 instruments and 14,000 samples per month with one small virtual machine for the databases, two redundant PCs for the remaining pipeline components and a three-node Slurm cluster for the analysis. The core facility runs the pipeline for three instruments on two small virtual machines and a shared Slurm cluster. The small enterprise with two instruments runs all pipeline components on a single PC. We estimate the operator time required for maintenance (assuming stable hardware) to be about 2 hours/month for our deployment, and less than 0.5 hours/month for that of the core facility.

**Table 2.** Stable deployments of AlphaKraken for three different workloads. Sample throughput given as average over September through November 2026.

| **site** | **no. of instruments** | **samples/ month** | **pipeline nodes** | **compute nodes** |
|---|---|---|---|---|
| our laboratory | ~13 | ~14,000 | *databases:* one virtual machine (Linux, 8 GB RAM, 4 AMD EPYC 7261 CPU Cores)<br>*other pipeline components*: two redundantly set up local PCs (Linux, one with 64 GB RAM and 10 Intel Core i9-10900K CPU cores, one with 128 GB RAM and 24 i9-13900 CPU cores) | dedicated three-node Slurm cluster (64 AMD EPYC 9374F CPU cores each) for MSQC-extractor and AlphaDIA, one Windows PC for special software, one Ubuntu Linux PC for DIA-NN |
| core facility | 3 | ~700 | *databases:* one virtual machine (Linux, 4 GB RAM, 2 AMD EPYC 7261 CPU Cores)<br>*other pipeline components:* one virtual machine (Linux, 8 GB RAM and 4 AMD EPYC 7261 CPU cores) | shared Slurm cluster |
| small enterprise | 2 | ~2000 | one PC (Linux, 32 GB RAM and 8 AMD Ryzen 7 9700X CPU cores) with all pipeline components | one-node self-managed Slurm cluster for MSQC-extractor and AlphaDIA, Windows PC running Spectronaut |

The pipeline can be introduced step by step. A laboratory can start with file discovery and a locally running MSQC-extractor only, which involves no write operations on the instruments or on the raw file storage. With growing confidence and demand, more functionality (e.g. file copying and purging) and/or components (e.g. more compute nodes) can be added later.

Setting up AlphaKraken requires a person who is comfortable with Linux, Docker and, depending on the setup, network file systems and distributed systems in general. This person could then also take on the operator role. The documentation and the agent skill shipped with the repository help with the setup. As an example, the deployment for the core facility was done within half a day by an expert. Troubleshooting is facilitated by AI agents, given they have the code, a description of the deployment and the respective error (e.g. provided by a log file) in context. The alerting system notifies operators in case the pipeline health requires attention (see Table S6). Because the need for distribution and the effort that comes with it scales with the expected workload, we think setting up the pipeline pays off already for laboratories with a single MS instrument at medium-high throughput.

### Limitations and Future Development

We designed AlphaKraken to be customized and extended through defined interfaces, for example for new analysis software. The implementations we provide follow the needs of our own laboratory and of a few others and are far from comprehensive. Analysis jobs cannot yet run on cloud compute instances, although the design allows for it. The tech stack and overall deployment design were chosen for robustness but require an increased initial setup effort. A “one-click installation” solution would either limit the flexibility or quickly grow hard to maintain and use. Access control is limited to basic authentication without control of who sees which data. All components are meant to run inside a protected internal network. Deployments without a file system shared by the file handling and the analysis parts require custom code. Finally, the end of an acquisition is detected by heuristics. They have proven robust but could be avoided if instrument vendors signaled the end of an acquisition, for example by a text file in the acquisition directory or through an API.

We plan to extend the customization options e.g. for alerts and data visualization, to adopt community formats such as mzQC^43^ for metrics or SDRF-Proteomics^44^ for metadata, and to provide an interface to proteomics data repositories like PRIDE^45^ or MassIVE.^46^ Native support of combined analyses, including downstream analysis e.g. by AlphaPeptTools^47^ would shorten the path from acquisition to final results further, especially for small projects. With a more general acquisition detection logic, the pipeline could also serve other data types, such as imaging data.

## Conclusions and Outlook

We consider the presented AlphaKraken pipeline as a building block towards a fully automated laboratory pipeline, covering the range from beginning of acquisition to data-driven decision making on single-sample analyses. It is a robust operational backbone open for extension, which lays a foundation for the support of more software tools and use cases. Automated on-the-fly processing of every MS raw file makes it possible to judge instrument performance and sample quality on a per-sample basis, and allows laboratories to detect issues earlier without entry barrier for users. Because results are indexed, the computational resources spent on the fly are largely recovered when the checkpoints are used in combined analyses. The pipeline is intended for laboratories and core facilities of any size, with flexible deployment options and scaling capabilities. The interfaces for AI agents allow automated data-driven decisions. Sample metadata are the next addition, which would allow instrument performance to be judged in context and maintenance to be predicted.

## Associated Content

### Supporting Information

The following Supporting Information is available free of charge: table S1 (overview of existing proteomics data pipelines), table S2 (input, operations, and output of the core pipeline components), table S3 (currently available MSQC-extractor metrics), table S4 (currently available AlphaDIA metrics), table S5 (examples for project-specific and default settings), table S6 (overview of existing alerts), table S7 (software availability). [PDF]

### Data and Software Availability

The source code of AlphaKraken is available at https://github.com/MannLabs/alphakraken under the Apache 2.0 license; the version described here (v0.15.0) is archived at doi.org/10.5281/zenodo.25299827. See table S7 for further details.

## Author Information

### Author Contributions

M.S., T.H., J.B.M.-R.: conceptualization; M.S.: implementation; P.S.: implementation of MSQC-extractor; M.B.L.: implementation of pump pressure alert and Skyline support; M.S., P.S., T.H., I.P., J.B.M.-R.: validation; M.T.S.: implementation of the predecessor tool “machinekraken”; M.S.: data analysis and visualization; M.S., J.B.M.-R.: writing – original draft; M.M.: Funding acquisition, project administration, resources, supervision; all authors: writing – review and editing.

### Notes

M.M. is an indirect investor in Evosep. M.S. is a consultant to ions.bio GmbH. The other authors declare no competing financial interest.

## Acknowledgments

We thank Dr. Barbara Steigenberger (MS core facility of the Max Planck Institute of Biochemistry), Dr. Sebastian Virreira Winter (ions.bio GmbH), and all members of the Proteomics and Signal Transduction Group for user feedback. This project was supported by the Max Planck Society for the Advancement of Science. Claude Code (Anthropic; models Claude Opus 5.5 and Claude Fable 5.1 and 5.2) was used to support data analysis, the creation of plots, literature research and proofreading of the manuscript. All output was reviewed and verified by the authors, who take full responsibility for the content.

## For Table of Contents Only

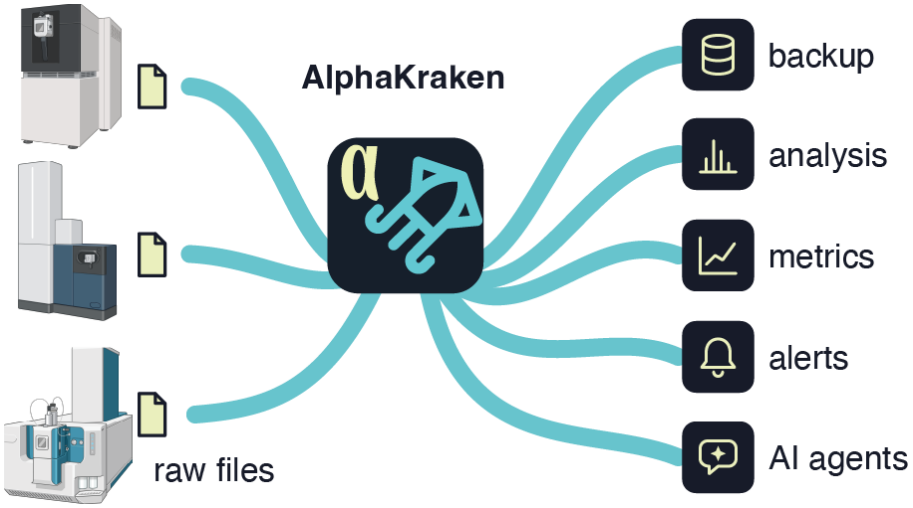

## Supporting information for

**Table S1.** Overview of existing automated proteomics data processing pipelines (“n.d.” = “not described”).

| **Tool** | **Description** | **Raw file discovery on instrument** | **Copy to central storage / backup** | **Cloud upload** | **Automated analysis** | **Analysis software** | **Open source** | **Multi-vendor** | **Deployment architecture** | **Alerting** | **Purge from instrument** |
|---|---|---|---|---|---|---|---|---|---|---|---|
| PRISM<sup>16</sup> (2006) | PNNL-internal data management system that captures raw files from instruments, archives them and pipelines them through plug-in analysis managers on a cluster. | yes (files pulled from instrument) | yes (storage servers, then archive) | no | all files | customizable (plug-in per tool) | no | n.d. (vendors not named) | replicable processing managers on added machines, single tracking database, RAID5 storage servers; state-machine job tracking | no | no (storage-server purge only) |
| Proteios SE<sup>28</sup> (2009) | Web-based LIMS and data repository in which users upload files and submit search and quantification jobs to a server-side queue. | no (manual upload) | partial (uploaded or URI-registered files per project; no automated copy from instrument; backup n.d.) | no | manual (user-submitted batch jobs) | customizable (Java plug-ins) | yes | n.d. (open formats only; vendors not named) | Tomcat/MySQL web server plus external search servers; redundancy n.d. | no | no |
| ProHits<sup>17</sup> (2010) | LIMS for AP-MS interaction proteomics that copies raw files from acquisition PCs on a schedule and runs Mascot, X!Tandem and TPP searches. | yes (scheduled copy from acquisition PCs) | yes | no | all files (optional, on a user-defined schedule) | fixed (Mascot, X!Tandem, TPP) | yes | n.d. (vendors not named) | dedicated PHP/MySQL server plus linked search-engine servers; multiple instruments and sites | no | no |
| SIMPATIQCO<sup>18</sup> (2012) | Server that collects QC runs from Thermo instruments, searches them with Mascot and tracks per-instrument performance metrics over time. | partial (QC files only; post-acquisition copy script or manual upload) | partial (copied for processing, not as backup) | no | QC subset | fixed (Mascot) | partial (source available; redistribution prohibited) | no (Thermo) | single Windows server for multiple instruments and labs | no | no |
| SprayQc<sup>19</sup> (2012) | Per-instrument monitor on the acquisition PC (or a separate PC) that watches LC, column oven, spray and acquisition in real time, stops oven and LC flow on failures, extracts post-run RAW metrics and emails the operator. | yes | yes (optional copy to network share) | no | all files (instrument metrics only, no search) | fixed (metric extraction only) | yes | no (Thermo) | standalone application per LC-MS system, no server | yes (email to experimenter and/or instrument-responsible person, resolved from filename) | yes (optional, oldest files on low disk space) |
| Panorama AutoQC<sup>20</sup> (2016) | Loader on the instrument PC that imports QC standard runs into Skyline on completion and uploads results to a Panorama server for control charts. | yes (QC folder watched) | no (only processed Skyline documents uploaded) | no | QC subset | fixed (Skyline) | yes | yes (via Skyline) | Loader with headless Skyline per instrument PC, single Panorama server | no | no |
| Firmiana<sup>26</sup> (2017) | Hosted cloud platform to which users upload raw files; experiments can be searched automatically on creation with Galaxy-based workflows. | no (manual upload) | yes (cloud repository) | yes | all files (triggered when an experiment is created) | fixed (Mascot, X!Tandem, iProphet) | partial (source on GitHub, no license) | yes | hosted service; single workstation (v1.0); HPC with active backup to a second supercomputer (v2.0, unreleased at publication) | no | no |
| QCloud<sup>15</sup> / QCloud2<sup>21</sup> (2018, 2021) | Hosted QC service (QCloud2 also locally installable) in which a thin client uploads QC runs selected by naming convention for automated OpenMS processing and web charts. | yes (QC files only, identified by file name) | yes (QC files only; self-archived on the service) | yes (QC files) | QC subset | fixed (OpenMS) | yes | partial (Thermo, SCIEX; Bruker n.d.) | central hosted service, optional standalone local/HPC install (QCloud2); pipeline scaled to dozens of instruments and sites | no (future work in 2018; n.d. in 2021) | no |
| Rapid QC-MS<sup>22</sup> (2024) | Tool on the acquisition PC that watches a job's output folder, converts each file with MSConvert, quantifies internal, reference and external standards with MS-DIAL and monitors them in untargeted LC-MS/MS runs. | yes (folder watched during a user-started job) | no | partial (optional workspace/SQLite sync to Google Drive; not raw files) | all files of a user-started job (standard targets only) | fixed (MSConvert, MS-DIAL) | yes | no (Thermo) | runs locally on each acquisition PC (Windows), no server; remote view via Google Drive-synced workspace; scalability across instruments and large specimen numbers claimed | yes (email or messaging app on failed/flagged internal standards) | no |
| MSConnect<sup>23</sup> (2025) | Data management platform with Windows upload agents, tiered backup and a worker-based task queue running customizable processing. | yes (agent on acquisition PC) | yes (tiered storage incl. offline) | no | all files | customizable (CLI wrappers) | yes | yes (Thermo, Bruker, Agilent) | single Docker server (PC or cloud) with multiple upload agents and a worker pool | no | no (purge on server storage tiers only) |
| QSample<sup>7</sup> (2025) | QC pipeline that transfers raw files from instruments, routes them by file-name tags to Nextflow search workflows and displays metrics in a web app. | yes (Rawocop agent on acquisition PC for Thermo RAW, or instrument-triggered scripts) | partial (files transferred into structured pipeline input folders; not framed as backup) | no | all files (tagged with request/application code) | fixed (choice of Comet, Mascot, FragPipe, DIA-NN) | yes | partial (Thermo, Bruker; SCIEX n.d.) | on-premises; Docker web server plus Nextflow compute on HPC or desktop | no | no |
| MSAID Platform<sup>6</sup> (2025) | Commercial cloud SaaS that uploads files via a CLI watcher and processes each on arrival with CHIMERYS in an autoscaling backend. | yes (folder watcher of the CLI client) | partial (cloud data lake; not intended as permanent storage) | yes (cloud-native) | all files | fixed (CHIMERYS) | no | no (Thermo only in paper; other vendors announced for 2025) | autoscaling cloud backend with redundant object storage, single availability zone; VPC and on-premise deployment planned | no | no |
| Ardia Platform<sup>24</sup> (2026) | Thermo Fisher on-premise data platform that receives files from Xcalibur on acquisition, stores and backs them up and processes them with Thermo applications. | yes (built into acquisition software) | yes | partial (on-premise server with cloud backup option) | all files | fixed (Thermo apps) | no | no (Thermo) | on-premise server; scaling across hybrid environments and disaster resilience claimed, no detail | partial (owner notification mentioned; no detail) | no |
| ProteoScape<sup>25</sup> /TwinScape<sup>27</sup> (2026) | Bruker GPU appliance that searches timsTOF data in real time during acquisition, with TwinScape as cloud QC monitoring across instruments. | yes (built into acquisition software) | partial (streamed data and results stored on processing box) | no (only QC summaries in TwinScape cloud) | all files (during acquisition) | fixed (Bruker engines) | no | no (Bruker) | one GPU box per instrument; TwinScape monitors hundreds of systems centrally | no | no |
| SCIEX OneOmics<sup>14</sup> (2026) | SCIEX-hosted cloud to which an uploader moves files after acquisition for storage and user-selected processing workflows. | yes (vendor companion app CloudConnect) | yes (cloud repository) | yes | manual (user selects workflows; automatic trigger n.d.) | fixed (SCIEX apps) | no | no (SCIEX) | vendor-hosted cloud, scaling not detailed | no | no |

**Table S2.** Input, operations, and output of the core pipeline components, grouped by function. Orchestration infrastructure (Airflow scheduler/api-server, PostgreSQL/Redis) and the MongoDB business database are omitted, as they implement no pipeline logic; see Figure 1.

| **Component** | **Input / parameters** | **Operations** | **Output** |
|---|---|---|---|
| ***Raw file handling*** |  |  |  |
| **InstrumentWatcher** (DAG) | Contents of acquisition directories exposed by the acquisition PCs<br>configured project IDs | Polls directories for new raw files (.raw, .wiff, .d); assigns unique ID; matches file name against project IDs; triggers AcquisitionHandler | Database record per raw file (ID, instrument, project association) |
| **AcquisitionHandler** (DAG) | Raw file ID; contents of acquisition directories exposed by the acquisition PCs | Monitors acquisition until completion; computes MD5 checksums; copies raw data to central storage; verifies copy; marks file as “purgeable”; triggers S3Uploader | Verified raw file copy on central file system; checksums, file sizes, and status in database |
| **FileRemover** (DAG, optional) | Raw file ID; free-space threshold; instrument disk state; backup state from database | Runs periodically; verifies an authoritative backup copy exists (checksum comparison); purges selected files from instrument | Reclaimed disk space on acquisition PC; updated file status in database |
| **S3Uploader** (DAG, optional) | Raw file ID; raw files on central file system; S3-compatible storage configuration | Uploads raw files to cloud storage; verifies transfer | Cloud backup copy; backup location in database |
| ***Raw file analysis and metrics*** |  |  |  |
| **AcquisitionProcessor** (DAG) | Raw file ID; raw file on central file system; project-specific settings (software, parameters, metrics, compute resources); auxiliary inputs (e.g., spectral libraries) | Submits analysis job(s) to compute nodes (Slurm via SSH, direct SSH); monitors execution; indexes results; computes and stores metrics | Analysis results (protein group/PSM tables, checkpoint files) on file system; metrics, result locations, and final status in database |
| **Analysis software** (bundled MSQC-extractor, or any CLI tool: AlphaDIA, DIA-NN, Spectronaut, Skyline, …) | Path to raw file; software-specific parameters and inputs; compute resources | Executes on compute nodes as configured per project | Software-specific result files, optionally metrics consumed by AcquisitionProcessor |
| ***Data access and alerting*** |  |  |  |
| **Web application** (Streamlit) | Business data from database; user-defined filters and settings | Renders tabular and interactive scatter views with trend lines and baseline overlays; shows system status; manages projects and analysis settings; admin section to manage users and alerts | Browser-based visualizations; table downloads; input lists (raw file/checkpoint locations) for downstream analyses; updated settings in database |
| **MCP server** | Business data from database<br>Requests from AI agents (Model Context Protocol) | Serves database contents programmatically; offers all non-admin functionality of the WebApp | Requested content (e.g. Raw file information and metrics) in an agent-readable format |
| **REST API** | Business data from database<br>HTTP requests from custom clients | Serves database contents programmatically; offers all non-admin functionality of the WebApp | Requested content (e.g. Raw file information and metrics) as JSON |
| **Alerting server** | Business data from database | Periodically evaluates conditions (e.g., pump pressure thresholds, queue stops, low disk space, technical errors) | Push notifications to channels or direct messages (messengers, SMS, E-Mail) |

**Table S3.** Currently available MSQC-extractor metrics.

| **Name** | **Thermo .raw** | **SCIEX .wiff** | **Bruker .d** |
|---|---|---|---|
| Median MS1 injection time | median injection time, MS1 (Evosep only) | – | – |
| Median MS2 injection time | median injection time, MS2 (Evosep only) | – | – |
| MS1 scan count | number of unique precursor_mz, MS1 | number of unique precursor_mz, MS1 | – |
| MS2 scan count | number of unique precursor_mz, MS2 | number of unique precursor_mz, MS2 | number of unique precursor indices |
| Median MS1 total ion current | median summed peak intensity, MS1 | median summed peak intensity, MS1 | median SummedIntensities, MsMsType==0 |
| Median MS2 total ion current | median summed peak intensity, MS2 | median summed peak intensity, MS2 | median SummedIntensities, MsMsType!=0 |
| Gradient length | max rt (min) | max rt (min) | max rt_values/60 (min) |
| Maximum Evosep pump pressure | max PumpHP_pressure | – | – |

**Table S4.** Currently available AlphaDIA metrics.

| **Name** | **Source file** | **Source column** | **Computation** |
|---|---|---|---|
| Protein groups identified | stat.tsv | search.proteins | mean |
| Precursors identified | stat.tsv | search.precursors | mean |
| Chromatographic peak width (FWHM) | stat.tsv | search.fwhm_rt | mean |
| Ion mobility peak width (FWHM) | stat.tsv | search.fwhm_mobility | mean |
| Optimized MS1 mass tolerance | stat.tsv | optimization.ms1_error | mean |
| Optimized MS2 mass tolerance | stat.tsv | optimization.ms2_error | mean |
| Optimized retention time tolerance | stat.tsv | optimization.rt_error | mean |
| Optimized ion mobility tolerance | stat.tsv | optimization.mobility_error | mean |
| MS1 mass calibration bias | stat.tsv | calibration.ms1_bias | mean |
| MS2 mass calibration bias | stat.tsv | calibration.ms2_bias | mean |
| Gradient length | stat.tsv | raw.gradient_length | mean, divided by 60 |
| Search time, optimization step | internal.tsv | duration_optimization | mean |
| Search time, extraction step | internal.tsv | duration_extraction | mean |
| Summed weighted MS1 intensity | precursors.parquet | weighted_ms1_intensity | sum |
| Summed protein group intensity | precursors.parquet | pg.intensity | sum |
| Precursor charge (mean / SD / median) | precursors.parquet | precursor.charge | mean / std / median |
| Precursor identification probability (mean / SD / median) | precursors.parquet | precursor.proba | mean / std / median |
| Median precursor fragment intensity | precursors.parquet | sum_b_ion_intensity, sum_y_ion_intensity | median of the row-wise sum |
| Peptide sequence length (mean / SD / median) | precursors.parquet | precursor.sequence | mean / std (ddof=1) / median of string length |

**Table S5.** Examples for project-specific and default settings.

| **project ID** | **sample type** | **associated raw files** | **configured settings (software and compute node)** |
|---|---|---|---|
| HELAQC | HeLa QC | *_HELAQC_*, e.g.<br>20260701_HELAQC_run1.raw<br>20260701_HELAQC_run2.raw<br>… | • settings A (MSQC-extractor on Slurm cluster)<br>• settings B (AlphaDIA with QC-specific configuration on Slurm cluster)<br>• settings C (DIA-NN with QC-specific configuration on Linux PC) |
| PROJECT1 | plasma | *_PROJECT1_*, e.g.<br>20260701_PROJECT1_run1.raw<br>20260701_PROJECT1_run2.raw<br>… | • settings A (MSQC-extractor on Slurm cluster)<br>• settings D (Spectronaut with plasma-specific configuration on Slurm cluster)<br>• settings E (user-provided analysis software on Windows PC) |
| *None* | any | all raw files not matching another project | • settings A (MSQC-extractor on Slurm cluster)<br>• settings F (AlphaDIA with default settings on Slurm cluster) |

**Table S6.**
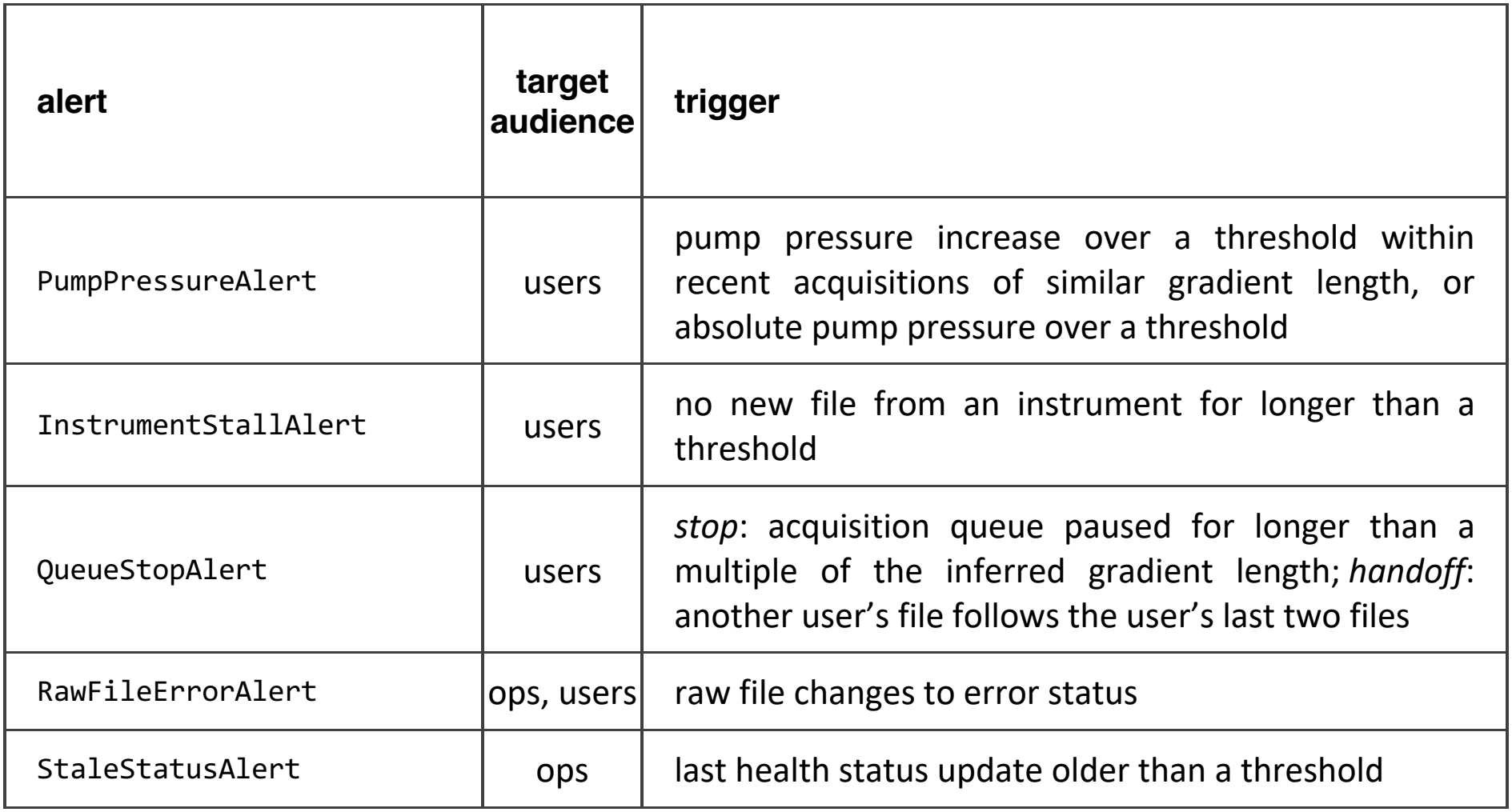
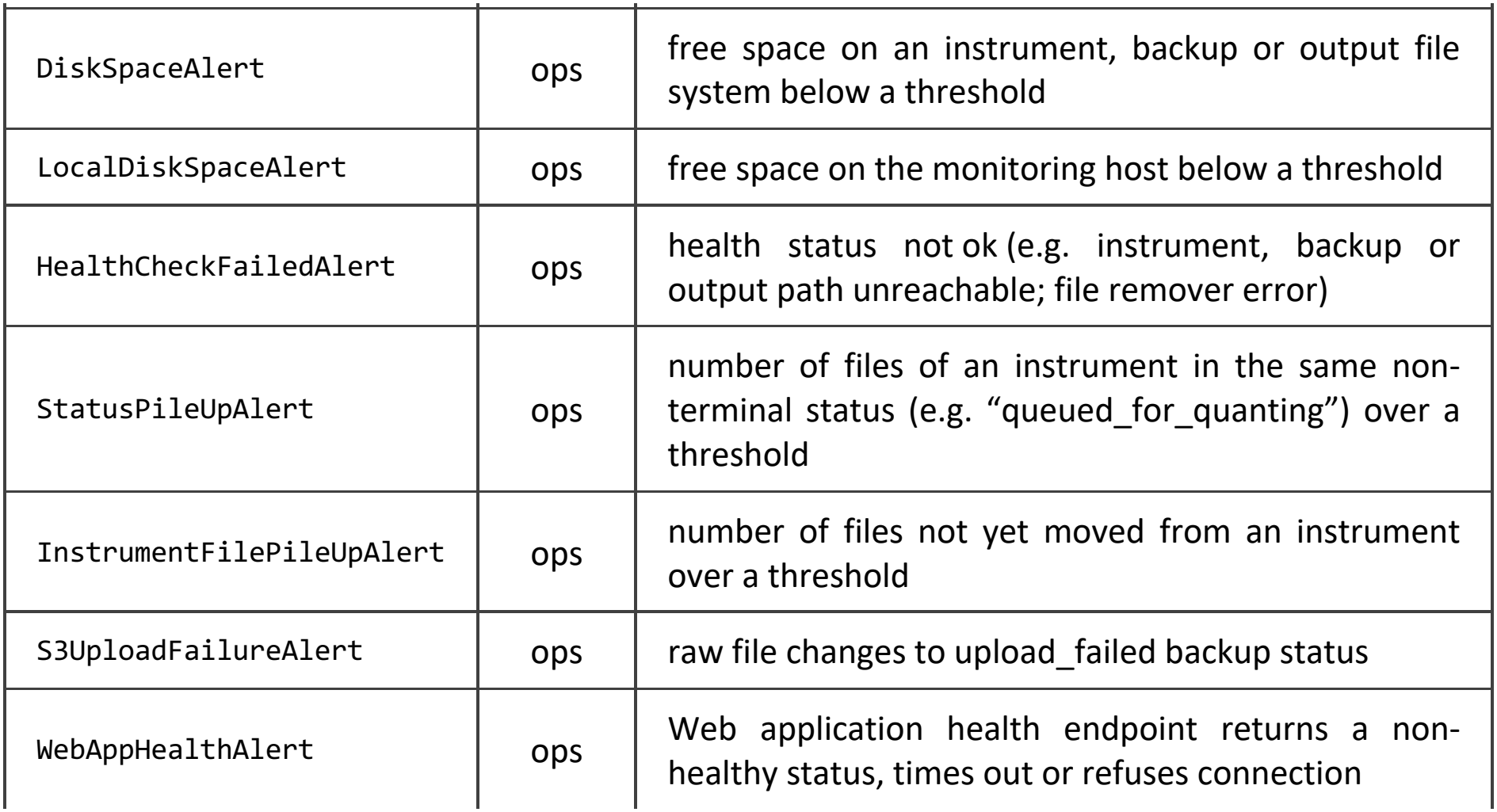
Overview of existing alerts and their target audience (operators and/or users). Thresholds are freely configurable.

| **alert** | **target audience** | **trigger** |
|---|---|---|
| PumpPressureAlert | users | pump pressure increase over a threshold within recent acquisitions of similar gradient length, or absolute pump pressure over a threshold |
| InstrumentStallAlert | users | no new file from an instrument for longer than a threshold |
| QueueStopAlert | users | *stop*: acquisition queue paused for longer than a multiple of the inferred gradient length; *handoff*: another user’s file follows the user’s last two files |
| RawFileErrorAlert | ops, users | raw file changes to error status |
| StaleStatusAlert | ops | last health status update older than a threshold |
| DiskSpaceAlert | ops | free space on an instrument, backup or output file system below a threshold |
| LocalDiskSpaceAlert | ops | free space on the monitoring host below a threshold |
| HealthCheckFailedAlert | ops | health status not ok (e.g. instrument, backup or output path unreachable; file remover error) |
| StatusPileUpAlert | ops | number of files of an instrument in the same non-terminal status (e.g. “queued_for_quanting”) over a threshold |
| InstrumentFilePileUpAlert | ops | number of files not yet moved from an instrument over a threshold |
| S3UploadFailureAlert | ops | raw file changes to upload_failed backup status |
| WebAppHealthAlert | ops | Web application health endpoint returns a non-healthy status, times out or refuses connection |

**Table S7.** Software availability.

| Software name | AlphaKraken |
|---|---|
| Version described | v0.15.0 |
| Source code repository | https://github.com/MannLabs/alphakraken |
| Persistent identifier | doi.org/10.5281/zenodo.25299827 |
| License | Apache 2.0 |
| Programming language(s) | Python 3.13 |
| Platforms | Linux, macOS, Windows, web browser |
| Installation | Docker image |
| Documentation | https://github.com/MannLabs/alphakraken/tree/main/docs |
| Test data | https://www.ebi.ac.uk/pride/archive/projects/PXD089358 |
| Citation metadata | CITATION.cff |
| Issue tracker | https://github.com/MannLabs/alphakraken/issues |

